# The impact of breeding experience and body size on group interactions and fitness in a facultatively co-breeding species

**DOI:** 10.64898/2026.12.10.773119

**Authors:** Long Ma, Martijn Hammers, Koen J. van Benthem, Jan Komdeur

## Abstract

1. Prior breeding experiences in early life can affect an individual’s behaviour and fitness during later life across animal species, with these effects often modulated by social contexts. Nevertheless, for social species that facultatively form groups, it remains unclear how individual behaviour and social dynamics are influenced by both breeding experience and individual states of group members.
2. Here, we experimentally investigated how prior breeding experience and body size affect behaviour, social interactions, and fitness outcomes in the burying beetle *Nicrophorus vespilloides*. Although these beetles typically breed alone or in pairs, co-breeding, where multiple individuals reproduce and raise offspring collectively on a single carcass, may also occur. In such groups, competition over resources and reproduction is common, with a dominance hierarchy between individuals. We evaluated the combined effects of prior breeding experience and body size of focal individuals and other group members on aggressive interactions, parental care, and reproductive outcomes during a co-breeding event.
3. We found that pairs of large individuals with breeding experience encountered less aggression compared to inexperienced large pairs, resulting in fewer injuries, particularly when small pairs were inexperienced. Large individuals with breeding experience provided comparable rates of care but suffered greater mass loss compared to inexperienced large individuals. In contrast, small individuals with breeding experience showed reduced parental care and higher mass loss compared to inexperienced small individuals, likely due to avoidance of aggressive interactions with conspecifics. Groups with experienced large individuals produced larger clutch sizes than those with inexperienced large individuals. In contrast, reproductive success, measured as the number of offspring produced, was enhanced when small individuals were experienced rather than inexperienced.
4. These results suggest that both large and small individuals could benefit from the presence of experienced individuals in co-breeding groups, as they confer advantages in terms of fewer aggressive interactions and higher reproductive success. Our results highlight the importance of an individual’s breeding experience and that of other group members for mediating individual behaviour and social interactions in groups.

## 1 INTRODUCTION

In social animals, conspecific individuals interact to form groups that exhibit cooperative behaviours, social hierarchies, and conflict management (Clutton-Brock, 2009; Ward & Webster, 2016; Young et al., 2006). Group structure and stability vary across species. In obligate social species, individuals form stable, long-term groups with cohesive bonds; for example, connected groups in many primates (Courchamp & Macdonald, 2001; Silk, 2007), and cooperative breeding groups in some birds (e.g., white-winged choughs; Leon et al., 2022). In contrast, facultative social species form groups under certain circumstances, such as during mating and offspring rearing (Emlen, 1997; Johnson et al., 2002). Across both animal groups, individuals employ various behavioural strategies to manage cooperation and social conflicts (Clutton-Brock, 2009; Young et al., 2006). These include reproductive synchrony (Bray et al., 2016; Hodge et al., 2011), reciprocation (e.g., allogrooming; Barrett et al., 2002), and the use of social displays, such as submissive displays by subordinates and threat displays by dominants instead of overt aggression (Arnold & Taborsky, 2010; Taborsky et al., 2012). Individuals often adjust their behaviour in response to the presence and behaviour of other group members in order to maximize their fitness (Keller & Nonacs, 1993; Nowak et al., 2010). However, these behavioural adjustments also depend on an individual’s internal state (Mulrey et al., 2015; Schuett et al., 2010), e.g., breeding experience (Hsu et al., 2006; Lerena et al., 2021), and the social hierarchy within a group (Taborsky et al., 2012; Wong et al., 2008). Deciphering how individuals plastically adjust behaviour in response to their social environment helps to understand how internal states and social interactions affect individual fitness benefits and cooperation in animal groups.

The state of an individual refers to a set of different characteristics, including body traits such as size and age, as well as prior experiences, which are found to determine an individual’s physical conditions and associated behaviour (Huntingford et al., 1990; Schuett et al., 2010). Furthermore, such state-dependent effects result in variation in individual behaviour across different social contexts (Mulrey et al., 2015; Sih et al., 2004). For example, the establishment of a dominance hierarchy in animal groups is generally associated with asymmetries in resource-holding potential between individuals, such as a size-related difference in fighting ability (Huntingford et al., 1990), and age-specific advantages (Creel & Waser, 1997). Specifically, larger, and older individuals, who are more likely to win contests, may have an advantage in monopolizing resources over smaller and younger individuals. Many studies have documented the impact of prior experience on an individual’s behaviour and its social status (Hsu et al., 2006; Lerena et al., 2021; Van Wilgenburg et al., 2010). For example, individuals with fighting experience tend to remain aggressive and fight in future social interactions, potentially gaining a greater reproductive success, compared to naïve individuals (Byholm et al., 2011; Laskowski et al., 2016).

Breeding experience, an individual’s prior history with reproductive activities, can encompass multiple components, from successfully mating and producing offspring to parental care until independence (Forslund & Pärt, 1995; Pitera et al., 2021). It is known to play a crucial role in shaping future aggressive and parental behaviours across social contexts, which, in turn, affects social interactions and fitness (e.g., the intensity of aggression; Balkiz et al., 2010; Forslund & Pärt, 1995; Pitera et al., 2021; Santangelo, 2015). For example, female rats with breeding experience exhibit increased maternal aggression during subsequent lactation, with rapidly initiated aggression and more frequency in attacks, compared to virgin females (Nephew et al., 2009). Similarly, breeding individuals with prior breeding experience may show increased parental investment, compared to inexperienced ones (Peralta-Sánchez et al., 2020; Santangelo, 2015). One explanation for these effects is that prior breeding experience and investment affect an individual’s physical (e.g., body mass) and physiological condition (e.g., immunity; Bauch et al., 2010; Limmer & Becker, 2007). This highlights the importance of fitness costs in terms of energy and time incurred from prior breeding event(s) (Cichoñ, 2003; Part, 1995), resulting in an optimization of resource allocation between current and future reproduction (Flatt & Heyland, 2011; Roff et al., 2002; Trivers, 1985). Meanwhile, having breeding experience is also associated with improvements in fighting ability and reproductive performance, for example, experienced individuals tend to be more effective foragers or have better performance in incubation and brood care than inexperienced individuals (Broussard et al., 2008; Fowler, 1995; Macbeth & Luine, 2010). Although the role of prior breeding experience has been well documented for solitary individuals and breeding pairs across species (Nephew et al., 2009; Pitera et al., 2021), its impacts in social species that facultatively form groups remain less well understood. In animal groups, an individual’s behaviour and fitness are strongly influenced by its social status and social interactions with other group members (Taborsky et al., 2012). However, few experimental studies have explored whether and how breeding experience and other internal states of focal individuals and that of other group members shape behaviour and social interactions (Baran & Adkins-Regan, 2014; Pradel et al., 2012).

How state-dependent effects (e.g., age, body size, and breeding experience) lead to variation in individual parental behaviour and investment has been examined in the biparental care system of burying beetles (Benowitz et al., 2013; Lee et al., 2014; Pilakouta et al., 2015; Steiger, 2013). Burying beetles breed on carcasses of small vertebrates and raise their offspring as pairs, i.e., biparental care (Potticary et al., 2024; Scott, 1998). Moreover, multiple beetles may breed collectively on a single carcass and facultatively form co-breeding groups, preparing a single carcass jointly, reproducing and provisioning offspring together (Eggert et al., 2008; Eggert & Müller, 2000; Richardson & Smiseth, 2020). In burying beetles, a focal parent adjusts its level of care and parental investment to variation in its own state and that of its partner. Some studies have reported the impacts of breeding experience on an individual’s parental behaviour and investment (Billman et al., 2014; Creighton et al., 2009; Ward et al., 2009), as well as its competitive ability (Richardson et al., 2020). For instance, in *N. orbicollis*, females with breeding experience tend to increase their parental investment and allocate more resources to offspring compared to females without breeding experience (Billman et al., 2014; Creighton et al., 2009). Conversely, in *N. vespilloides*, females investing greater effort in prior reproduction exhibit reduced competitive ability, although these costs can be partially offset by the direct benefits of breeding (Richardson et al., 2020; Trumbo & Robinson, 2004). It is unknown, however, how the dynamics of social behaviour and interactions in co-breeding groups are influenced by differences in components of the group members’ state, including individual prior breeding experience and body size.

Therefore, using facultatively co-breeding groups of the burying beetles *Nicrophorus vespilloides*, we investigated the combined effects of prior breeding experience and body size on social interactions, individual parental behaviour, and reproductive success. Prior breeding experience was defined as whether an individual had previously reproduced once and engaged in a complete reproductive attempt (i.e., from carcass preparation through larval provisioning) within a breeding pair, and body size was categorized as either “large” or “small”. Body size was included in the analysis, because in the co-breeding groups, a size-related dominance typically emerges, with larger individuals often dominating, having preferential access to the carcass and producing most offspring (Komdeur et al., 2013; Müller et al., 1990). Conversely, smaller individuals tend to be subordinate, having restricted access to the carcass, but still sharing a proportion of reproduction and assist in offspring care (Eggert et al., 2008; Müller et al., 2007). While body size is a strong predictor of competitive ability and dominance, it may also influence parenting behaviour and fitness independently of dominance status (Eggert & Müller, 1992; Huntingford et al., 1990; Steiger, 2013). To acknowledge this close correlation without equating body size and dominance status completely, we categorize individuals as “large” (typically dominant) or “small” (typically subordinate), reflecting their size-related social status.

The present study addresses four primary aims (summarized in Table 1). First, we experimentally investigated whether and how the prior breeding experience and body size of focal individuals, in combination with that of other group members, influenced aggression levels in co-breeding groups, measured through individual injury and survival. We expect experienced individuals to increase their parental effort, and this could lower the aggression and degree of injury. Second, we examined the combined effects of prior breeding experience and body size on individual parental care behaviour and investment, as well as on group-level performance in carcass burial and total parental care. Third, we assessed how these individual traits shape egg laying behaviour and overall reproductive success. Because breeding is energetically costly, we expect experienced individuals to have reduced body condition compared to inexperienced ones. Consequently, experienced individuals may either increase current reproductive effort despite this cost (terminal investment) or conserve resources for future reproduction, predicting corresponding shifts in individual contribution to group-level tasks, egg-laying effort, reproductive success, and the balance of cooperation versus conflict among co-breeding group members. Fourth, we examined the specific effects of prior parental investment and prior reproduction of individuals on their subsequent parental behaviour and investment, and reproductive success. This allowed us to test whether the impacts of prior breeding experience are driven by terminal investment or are simply by-effects of resource allocation trade-offs between reproductive events (Richardson et al., 2020; Wang et al., 2021).

**Table 1:** Summary of experimental aims, rationales, predictions, and findings.

| Aim / Investigation | Rationale | Measured metric | Prediction |  |  | Key results | Supports for predictions |
|  |  |  | Breeding experience | Size-specific prediction: Experience × Body size |  |  |  |
|---|---|---|---|---|---|---|---|
| 1. Injury degree & Survival | *Prior breeding often imposes costs on individuals, reducing their competitive ability (Creigton et al., 2009; Pitera et al., 2021).<br>*Body size determines competitive advantage and dominance. | Injury degree | Prior breeding experience lowers aggression levels within groups, reflected by reduced injury rates. | Large | Fewer injuries due to size-related dominance advantage | Fewer injuries | Partially supported (Fig. 2; Table S1) |
|  |  |  |  | Small | More injuries due to competitive asymmetry | Unchanged |  |
|  |  | Survival | Prior breeding experience results in lower survival for individuals. | Large | Lower survival | Unaffected | Not supported (Table S1) |
|  |  |  |  | Small | Lower survival | Unaffected |  |
| 2. Parental care & Group performance | *Individuals strategically increase reproductive investment to their current breeding attempt due to lower residual reproductive values, such as declining body conditions (Terminal investment hypothesis: Nephew et al., 2009; Cant, 2011).<br>*Alternatively, the costs of prior breeding may force individuals to prioritize self-maintenance over group cooperation (Lee et al., 2014; Richardson et al., 2020).<br>*Group benefits: Collective efforts, such as joint carcass preparation, generate shared benefits for all individuals, leading to greater reproductive success (Liu, Chan, et al., 2020; Ma et al., 2022). | Parental care & investment | Experienced individuals would increase their parental care investment to current reproduction compared to those without breeding experience. | Large | Increase or maintain care | Similar care but lose more mass | Supported (Fig. 3; Table S2) |
|  |  |  |  | Small | Reduce care due to constraints associated with individual subordinate status | Reduce care and lose more mass |  |
|  |  | Total parental care in groups | The presence of individuals with breeding experience results in less total parental care at the group level. | Large | Reduced total parental care | Unaffected | Partially supported (Fig. 4; Table S2) |
|  |  |  |  | Small | Reduced total parental care |  |  |
|  |  | Carcass burial | The presence of experienced individuals will reduce group-level performance in carcass burial. | Large | Lower carcass burial | Lower carcass burial, particularly when paired with inexperienced, large individuals | Supported (Fig. 5; Table S4) |
|  |  |  |  | Small | Lower carcass burial |  |  |
| 3. Egg-laying & Reproductive success | *Beetles adjust their egg laying behaviour in response to the presence of others, such that egg laying occurs synchronously to minimize the risk of infanticide and reproductive conflict (Eggert & Müller, 2000; Müller et al., 1990, 2007).<br>*Prior breeding also alters egg-laying capacity or allow for strategic maternal sperm storage (House et al., 2007; Riehl, 2021; Sakaluk & Müller, 2008). | Egg-laying timing | Prior experience will alter egg-laying patterns to mitigate conflict. | Large | Adjusted egg laying timing | Delayed onset of egg laying | Partially supported (Fig. 6; Table S5, S6) |
|  |  |  |  | Small |  |  |  |
|  | *Prior breeding imposes costs that reduce individual reproductive performance and success (Creigton et al., 2009; Pitera et al., 2021).<br>These negative effects are more pronounced when large individuals are experienced, as their reduced capability in monopolizing resource access and reproduction may disproportionately impact competitive interactions and overall group reproduction (Eggert et al., 2008; Ma et al., 2022; Riehl, 2021). | Egg production | Prior breeding experience reduces overall reproductive performance, causing individuals to adjust and lower egg laying. | Large | Less eggs laid | Less eggs laid | Partially supported (Fig. 6; Table S6) |
|  |  |  |  | Small | Less eggs laid |  |  |
|  |  | Reproductive success | The presence of experienced individuals reduces group reproductive success, yielding smaller brood size. | Large | Smaller brood sizes | Larger, particularly when both individuals are experienced | Not supported (Fig. 7; Table S7) |
|  |  |  |  | Small | Smaller brood sizes |  |  |
| 4.Resource allocation trade-offs<br>Effects of prior investment and prior reproduction on subsequent breeding. | *Prior reproductive investment and success heavily influence subsequent behaviour and fitness (Creighton et al., 2009; Wang et al., 2021).<br>*Life-history theory dictates trade-offs in resource allocation between reproductive events (Richardson et al., 2020). | Injury & Survival | Contrary to the terminal investment hypothesis, individuals with higher prior investment suffer greater costs and consequently invest less in current reproduction (Costs of reproduction hypothesis).<br>The impacts of prior breeding experience are by-effects of the costs and benefits associated with prior breeding. | Prior parental investment and prior reproductive success negatively impact individual injury and survival in co-breeding events. |  | Unaffected | Not supported (Table S9) |
|  |  | Parental care & Reproduction |  | Individuals with higher prior reproductive investment suffer higher costs, reducing parental care and reproductive success in co-breeding events. |  | Prior mass loss or prior reproductive success negatively influence current parental care. | Supported (Table S11) |

## 2 MATERIALS AND METHODS

### 2.1 Study species and co-breeding

Burying beetles utilise small vertebrate carcasses for breeding purposes, preparing the carcass as an edible nest of flesh by removing any fur or feathers, rolling the flesh into a ball, and preserving it with anti-microbial secretions (Cotter et al., 2011; Eggert et al., 2008). These beetles often breed in pairs, jointly preparing carcasses and providing care for their developing larvae, such as offspring provisioning, on the prepared carcass (Lee et al., 2014; Smiseth et al., 2005). In some cases, multiple individuals occupy a single carcass to co-breed in a group, where individuals collaborate to prepare a carcass, reproduce collectively, and provide cooperative parental care for all offspring (Liu, Chan, et al., 2020; Müller et al., 2007). In such breeding groups, a size-dependent dominance over carcasses occurs (Eggert et al., 2008; Ma et al., 2022, 2025), where typically the larger pairs of individuals (i.e., dominants) monopolize access to the carcass and produce most offspring as the main caregivers. Conversely, subordinate females often produce a proportion of offspring and may provide post-hatching care together with dominants towards all offspring, occasionally feeding all offspring side-by-side, or become brood parasites without providing care (Eggert & Müller, 2000; Trumbo & Wilson, 1993). Subordinate males have little access to the carcass and rarely sire offspring (Bartlett, 1987). Intense reproductive competition lasts over breeding between dominants and subordinates as neither of them are able to completely control the reproduction of others, e.g., both individuals being able to lay eggs and reproduce their own offspring (Müller et al., 1990, 2007). Consequently, reproductive skew, which is largely dependent on carcass availability, varies and is influenced by the reproductive strategies employed by individuals (Eggert & Müller, 2011; Richardson & Smiseth, 2020).

### 2.2 Animal population and husbandry

Burying beetles, *N. vespilloides*, used for experiments were from the F_2_ generation of an outbred laboratory population at the Animal Facility of the University of Groningen. The laboratory population was derived from a cross-breed of two strains: one was descended from F_2_ of wild-caught beetles from ‘De Vosbergen’ (53°08’N, 06°35’E), Eelde, the Netherlands, from May to September in 2016 and 2017, while the other one was generated from a laboratory population at Leiden University, the Netherlands. Three to six same-sex adults that originated from the same brood were housed in a clear plastic rearing container (10 × 5 cm and 8.5 cm high) with moist peat and fed with chicken livers once a week. This rearing setup did not allow individuals to gain direct breeding experience and other social cues about contest and reproduction. All adults were kept with a small group and were reared in the absence of a breeding resource (e.g., a mouse carcass), which reduced direct fights among beetles (Lee et al., 2014). Throughout the experiment, all adults and offspring were maintained at 20 ℃ with a 16 h: 8 h light: dark photoperiod.

### 2.3 Experimental design and procedures

In order to examine the combined influences of breeding experience and body size on aggressive interactions, individual parental behaviour and reproductive success in co-breeding groups, we performed an experiment, which consisted of two consecutive parts (Fig. 1). In the first part of the experiment (i.e., pair breeding events), we conducted an experiment to manipulate the prior breeding experience of individuals (individuals with or without breeding experience), whereas in the second part (i.e., co-breeding events), we created co-breeding groups and examined the effects of breeding experience on individual parental behaviour and reproductive success in these breeding groups. To experimentally create co-breeding groups, we introduced two pairs of beetles, involving one large and one small pair, differing by approximately 8.0 - 9.0% in body size (Fig. 1; Ma et al., 2022, 2025). A beetle’s body size positively affects its competitive ability, and thereby dominance status (Eggert & Müller, 1992). In this design we assume body size to be a proxy to dominance. In the first part of the experiment, we created similarly-sized pairs of beetles (one male and one female), by selecting unrelated virgin individuals aged approximately 30 days old at post-eclosion (n = 122 in total; mean difference _|female-male|_ in body size for each pair ± SE = 1.38 ± 0.15 mm; pronotum width measured as body size; Beeler et al., 2002). After ranking all beetle pairs by their average body size, they were classified into a large-pair or small-pair category based on their body size and designated size-related social status within their experimental group. This classification reflects relative size differences between two pairs of beetles within groups, not an absolute median split of the entire population. The large-pair category had a pronotum width of (mean ± SE) 5.61 ± 0.02 mm (N = 61; range: 5.20 – 5.99mm), while the small-pair category had a mean pronotum width of 5.13 ± 0.03 mm (N = 61, range: 4.54 – 5.39 mm). Because this classification was based on a fixed relative size difference within each group, there is some overlap in the absolute body size ranges between the two categories (Ma et al., 2022). Then, we manipulated the breeding experience of pairs by allowing them as pairs to breed on carcasses or not (with breeding experience: N = 60; no breeding experience: N = 62). We selected 30 pairs from each size category, and each pair was placed for 6 hours inside the rearing container filled with 2 cm of moist peat, which ensured each pair of beetles to copulate and females to be inseminated (Richardson & Smiseth, 2020). Then, each pair was transferred into a breeding container (23 × 19 cm and 12.5 cm high) filled with 3.0 cm of moist peat and was given a dead mouse of 15.0 ± 1.0 g to initiate a pair-breeding event. After breeding (i.e., when all larvae developed until independence and dispersed from the carcass), all surviving breeding pairs of beetles (58 out of 60 pairs) were classified as experienced pairs as they engaged in the complete breeding process and had produced larvae (experienced individuals; Smiseth et al., 2006). The pairs (4 out of 58 pairs) for which not all larvae survived to independence, were still classified as experienced, as our manipulation targeted exposure to the breeding process itself rather than only its reproductive success or outcome. As control groups, another 62 pairs of beetles (31 from large-pair and 31 from small-pair categories) were collected, and each pair was housed in a rearing container (10 × 5 cm and 8.5 cm high) filled with 3.0 cm of moist soil, fed with a small quantity (2.5 ± 0.25 g) of chicken livers twice a week as food resource to avoid any breeding events (e.g., egg laying). These beetles were classified as control pairs as they were not able to breed (individuals without breeding experience). After manipulating the prior breeding experience of pairs, each pair of beetles was weighed (mean mass for experienced, large-pairs ± SE = 295.34 ± 4.40 mg, range: 231.6 – 375.1 mg; for experienced, small-pairs ± SE = 247.53 ± 4.16 mg, range: 174.4 – 296.1 mg), and we found that all beetles lost some mass, with a significant sex difference (mean mass change for experienced females ± SE = −7.13 ± 0.70%; for experienced males ± SE = −11.40 ± 1.04%; F = 11.81, *p* < 0.001). Then, all beetles were kept for 10 days in a rearing container with 3.0 cm of moist peat. To reduce the potential effect of individual nutritional conditions (e.g., starvation) prior to breeding on fecundity and parental performance, beetles were fed with chicken livers (2.5 ± 0.25 g) twice to maintain basic requirements for energetic metabolism and survival, to be used for the second part of the experiment (Eggert et al., 2008).

**Figure 1.**
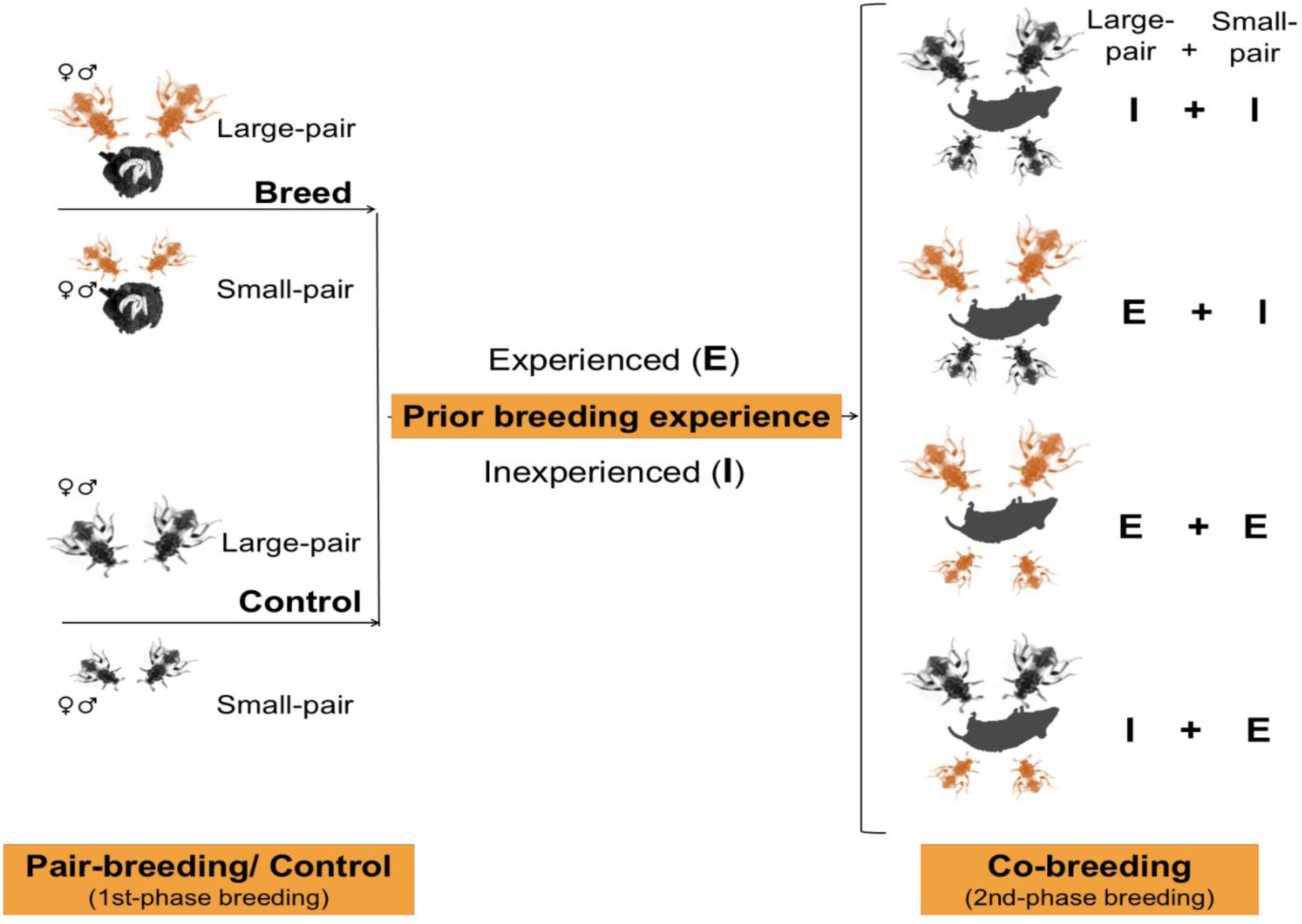
Schematic of the experimental protocol. The experiment consists of two parts. In the first part of the experiment (i.e., pair breeding events), we created breeders with (‘Experienced, E’) or without prior breeding experience (‘Inexperienced, I’) by making two groups: the first group of large and small pairs of beetles were able to breed on a small carcass (∼ 15.0 gram) (experienced group), while the second group of large and small pairs of beetles did not breed (inexperienced group). In the second part of the experiment (i.e., co-breeding events), one large (typically dominant) pair and one small (typically subordinate) pair were breeding together on a large carcass (∼ 25.0 gram). Four different treatments were constructed in the second part of the experiment: (1) inexperienced (I), large pairs with inexperienced, small pairs (I + I); (2) experienced (E), large pairs with inexperienced, small pairs (E + I); (3) experienced, large pairs with experienced, small pairs (E + E); and (4) inexperienced, large pairs with experienced, small pairs (I + E).

In the second part of the experiment, we constructed four different co-breeding groups from two pairs of beetles (large- vs small-pair category) varied in prior breeding experience (experienced, E vs. inexperienced, I; Fig. 1). Four different types of breeding groups were formed: (1) inexperienced, large pairs + inexperienced, small pairs (N = 15); (2) experienced, large pairs + inexperienced, small pairs (N = 16); (3) experienced, large pairs+ experienced, small pairs (N = 13); and (4) inexperienced, large pairs+ experienced, small pairs (N = 16) (Fig. 1). For each co-breeding group, two pairs of beetle individuals (mean difference _(large-small)/large_ in pronotum width between large and small pairs ± SE = 8.60 ± 0.23%), were selected and put together in a plastic rearing container filled with 3.0 cm of moist peat (Ma et al., 2022). We used a mouse carcass of 25.0 ± 2.0 g to initiate a breeding event. Previous studies in the beetles have shown significant occurrences of co-breeding events on carcasses of this size or larger (Eggert et al., 2008; Komdeur et al., 2013). In such co-breeding groups, both large and small pairs of beetles can work together to bury the same carcass and reproduce collectively and involve some degrees of shared breeding effort and care, such as providing care to each other’s young on the buried carcass (Müller et al., 2007), and larger pairs of individuals typically become dominants, monopolizing carcass access and reproduction (Eggert & Müller, 1992; Safryn & Scott, 2000).

One hour before the start of the experiment, all beetles were weighed (accuracy: 0.1 mg; mean mass for experienced, large pairs ± SE = 297.53 ± 4.28 mg, for experienced, small pairs ± SE = 247.53 ± 4.16 mg; for inexperienced, large pairs ± SE = 283.26 ± 6.09 mg, for inexperienced, small pairs ± SE = 223.04 ± 3.82 mg; experience: F = 139.07, *p* < 0.001; size category: F = 17.21, *p* < 0.001; experience × size category: F = 1.19, *p* = 0.28). To facilitate individual recognition of beetles by the observer, each large or small pair was marked by making one hole in either the left or right elytra with a 00-insect pin, respectively. This marking method does not harm the beetles or influence their behaviour (Wang et al., 2021). In total, we gained 55 co-breeding groups. Several groups were excluded from subsequent analyses (4 out of 13 in the treatment group (3), and 1 out of 16 in the treatment group (4)), as the accidental death of at least one large individual disrupted the binary dominance structure between large and small individuals, influencing their social interactions and behaviours.

### 2.4 Behavioural observations and reproductive measures

In both parts of the experiment, parental behaviour and investment of each beetle and reproductive success of breeding events were recorded. During the entire period of each breeding event (from the onset of experimentation until larval dispersal from the carcass), we used scan sampling to monitor beetle activity on and around the carcass twice a day (at 9:00 and 17:00) on a daily basis under red-light conditions (mean ± SE of total number of observational checks for each group = 15.80 ± 0.28). During each 30-second check, we observed whether an individual was engaged in parental care behaviour, defined as active, sustained interaction with the carcass or brood (e.g., carcass preparation, maintenance, or larval provisioning), which was differentiated from simply wandering or resting on and around the carcass (Liu, Chen, et al., 2020). If beetles or the carcass were fully obscured by peat, the top layer of peat was gently removed to confirm behaviour. We used a combined measure of parental care behaviour that included both indirect care (preparing and preserving the carcass, such as carcass burial and maintenance) and direct care, which involves provisioning larvae on the carcass (Lee et al., 2014; Smiseth et al., 2005), as these behaviours are difficult to distinguish reliably in a subterranean context and both represent active investments in the breeding attempt. We defined the individual rate of parental care by calculating the proportion of times that each individual was present providing care on the carcass during the entire observation period (Smiseth et al., 2005). For pairs, the total rate of parental care by large pairs or small pairs of individuals was calculated as the proportion of observations in which both members of large and small pairs were present on the carcass. Similarly, the total group rate of parental care was calculated based on the proportion of observations in which all group members were present on the carcass. As an indicator of co-breeding and tolerance, we also quantified the rate of inter-pair co-occurrence on the carcass, defined as the proportion of observation time during which at least one individual from the large pair and one from the small pair were present simultaneously. As an indicator of parental investment towards current reproduction and the associated reproductive costs (Creighton et al., 2009; Wang et al., 2021), we also calculated the relative body mass change of adults over the breeding event as follows: mass change = [final mass – initial mass]/ initial mass. At larval dispersal from the carcass, we recorded the number of larvae (brood size) and weighed the brood (brood mass), and the mean larval mass (brood mass/brood size) and weighed surviving parents. In our study, brood size and mass were used to assess the reproductive success of groups. After taking these measures, we transferred all dispersing larvae to new boxes filled with new moist peat, to allow them to pupate and emerge as adults. Finally, for each group we recorded the number of newly-emerged offspring.

For each individual, we recorded injury status (injured or uninjured) and the degree of injury (an injury index ranging from 0 to 10) at the larvae dispersal. This index was determined by inspecting 10 distinct body parts (i.e., two antennae, six legs, and two elytra) and counting the number of injured parts (Chen et al., 2020; Liu, Chen, et al., 2020). We also recorded individual survival at the end of the experiment as a measure for costs of competition and breeding. To assess group-level coordination and efficiency in carcass burial and preparation, we quantified the degree of carcass burial over observational time by recording the fraction of the carcass above the ground of peat and its roundness (De Gasperin et al., 2016; Liu et al., 2020). This metric serves specifically as an assay of group-level investment and performance in resource preparation and defense, independent of subsequent measures of parental care or reproductive output (Sun et al., 2014; Chen et al., 2020; Liu et al., 2020). To examine egg laying behaviour in co-breeding groups, we recorded the start and period time of egg laying of groups, by checking the presence or absence of visible eggs through the bottom of each transparent container twice a day (at 9:00 and 17:00) on a daily basis until the completion of egg laying (Ford & Smiseth, 2016). While prior studies using thinner peat layers (∼ 1cm) have established a strongly positive correlation between visible and total eggs (e.g., Monteith et al., 2012; Richardson et al., 2021), we acknowledge that in our deeper layers of peat (∼ 3 cm), eggs suspended in the upper layers may not be visible through the bottom, potentially leading to an underestimation of absolute clutch size, particularly for larger clutches (Richardson & Smiseth, 2020). However, this potential bias was consistent across all experimental groups. Therefore, the number of eggs visible at the bottom served as a reliable comparative proxy for the relative clutch size of each group across treatments. Because females often oviposit even when some larvae have hatched on the carcass, we recorded the number of eggs until the end of egg laying when all eggs hatched (i.e., no eggs found at the bottom of the container) or no more eggs were laid, because females may produce some eggs that failed to hatch. We recorded number of eggs over observational time, the onset time of egg-laying, the peak egg-laying time (when the maximum number of visible eggs was recorded), larvae-hatching time (the onset time of larvae hatching) and duration time of egg-laying (the period from the onset time until the end time of egg laying). The relative clutch size of a group was defined as the highest number of eggs counted during these observations.

### 2.5 Statistical analyses

All data were analysed using R version 4.2.2 (R Core Team 2022), with analyses mainly being performed with packages: *car* (Fox & Weisberg, 2019), *DHARMa* (Hartig, 2024), *emmeans* (Lenth, 2023), and *lme4* (Bates et al., 2015). Model structures were defined a priori based on the research hypotheses, with all variables of interest and their interactions included. Model fits were evaluated using the *simulateResiduals* function (package “*DHARMa*”) to assess residual distributions and overall model adequacy. Additionally, we tested for zero-inflation by comparing observed zero counts against expected distribution derived from model simulations using the *testZeroInflation* function (package “*DHARMa*”). Models with acceptable diagnostic performance were selected as the final models, and statistical results for terms in the final models were shown (see Supplementary materials). For all models, likelihood ratios tests for the main effects and interactions were conducted using the Anova function in the ‘*car*’ package. The post hoc comparisons for interaction terms were performed using the “*emmeans*” package. All statistical results and terms for each final models were shown in the supplementary materials.

For our analyses of individual injury and survival, we used all co-breeding groups (N = 54; one group from treatment (1) was excluded due to missing data). We initially fitted generalized linear mixed models (GLMMs) to assess individual injury status (injured vs uninjured; with a binomial error structure) and injury degree (calculated as the fraction of injured body parts out of ten; with a binomial error structure) and survival (Y/N; with a binomial error structure) at the end of the experiment. These models included sex, body size (large versus small), absolute body size, the level of breeding experience of large and small pairs (experienced, E/ inexperienced, I) and their interactions as explanatory variables, with group identity as a random effect. However, as the variance associated with group identity was effectively zero, we simplified to the models as generalized linear models (GLMs) without random effects. All reported results on injury degree and survival are therefore based on these final GLM analyses (all statistical results and terms for final models shown in the supplementary materials, Table S1). Because individual absolute body size had no significant effect in any models (Table S1 and S2), all findings presented are based on the models where absolute size was excluded.

For our analyses of parental behaviour and investment (i.e., parental care rate and mass change) for each individual and for each pair, and for reproductive success for each group, we included only those groups for which both of the large individuals and at least one small individual survived until larval dispersal, because in cases when both or one of large individuals died during the experiment, this might affect the parental behaviour of the remaining individuals and associated reproductive success in these groups (Eggert & Sakaluk, 2000). We ran a GLMM (with a binomial error structure) to analyse the individual rate of parental care and a linear mixed model (LMM, with a normally distributed error structure) to analyse mass changes. In these models, we used sex, size (large versus small), absolute body size, the level of breeding experience of large and small pairs (E / I) and their interactions as explanatory variables and group identity as a random effect. To uncover the effect of breeding experience on the total rate of parental care by pairs or by groups and the rate of inter-pair co-occurrence on the carcass, we ran GLM or GLMM (with a binomial error structure) and included the breeding experience of large and small individuals (Yes/No) and their interactions as explanatory variables. We also ran an LMM (with a normally distributed error structure) to analyse the degree of carcass burial using observational time, breeding experience of large and small individuals and their interactions as explanatory variables and group identity as a random effect.

To examine the impact of breeding experience of individuals on the egg laying of individuals in co-breeding groups, we ran LMs or GLMs (fitted with Poisson error structures) to analyse onset time of egg-laying, peak time of egg-laying, larvae-hatching time, and relative clutch size of groups, using breeding experience of large and small pairs and their interactions as explanatory variables. In burying beetles, individuals adjust their egg-laying behaviour based on the process of carcass burial, which subsequently influences larval hatching. For example, larvae that hatch on fully buried or unprepared carcasses show different fitness benefits (Trumbo, 2017). To assess the correlation between egg-laying and carcass burial in co-breeding events, we also used a polynomial GLM to analyse the number of eggs laid over observational time. In the model, we included burial degree of carcass and its quadratic term (burial degree^2^), breeding experience of both large and small pairs, as well as their interactions as explanatory variables.

For the analyses about the reproductive success of groups, we ran a GLM (with Poisson error structures) and a LM to analyse brood size and mass, respectively, using the breeding experience of large and small pairs and their interaction as explanatory variables. To determine whether the effects of prior breeding experience on individual behaviour and fitness are simply reflect the direct costs or benefits of previous breeding event(s), we examined how prior parental investment (e.g., mass change during breeding) and prior reproductive success influenced subsequent parental care and fitness outcomes (e.g., survival; Wang et al., 2021). Specifically, we analysed these effects during the subsequent co-breeding events, using GLM(M)s or LMs fitted with either binomial or Gaussian error structures. In these models, explanatory variables included sex, size, time spent on the carcass and mass change (also standardized by the number of larvae that pairs cared for) of each individual (or reproductive success, such as brood size and mass) during prior pair breeding events, and their interactions.

To put the found effect sizes in perspective, we analysed the power of detecting these effects when hypothetically repeating the experiment with different sample sizes. We did so through a power analysis via computational simulations (see Supplementary Material). This analysis evaluated whether the observed effect sizes would be consistently detectable given the limitations of our sample size, as well as at which sample sizes small effects might become detectable. We estimated the empirical power of statistical tests given our sample size and our observed effect sizes and evaluated the proportion of times that the coefficient was statistically significant (p < 0.05). A high proportion suggests adequate power, while a low proportion may indicate a risk of Type II errors (false negatives). The simulation results demonstrated that our statistical power to detect the primary significant effects was sufficient (power > 80%). This is expected, since power at actual sample size is related to the effect size itself. Moreover, for the vast majority of models, doubling the sample size had a relatively small effect on the power of terms that are not significant in the original models.

## 3 RESULTS

### 3.1 Influence of breeding experience and body size on degree of injury and survival

Across all co-breeding groups, large pairs of individuals experienced significantly lower injury degree compared to small individuals (prob. ± SE: 0.07 ± 0.01 vs. 0.19 ± 0.01; odds.ratio = 0.34, 95%CI: 0.25 – 0.45; *χ^2^*= 61.49, *p* < 0.001; Table S1). Consistent with our predictions, experienced large individuals sustained fewer injuries than inexperienced ones when small individuals were inexperienced (odds.ratio = 2.29, 95%CI = 1.06 – 4.96; z = 2.76, *p* = 0.03; Fig. 2; Table S1), whereas such an effect was not found when small individuals were experienced (Fig. 2; Table S1). However, the injury degree of small individuals was unaffected by their breeding experience and that of their co-breeders (Fig. 2; Table S1).

**Figure 2.**
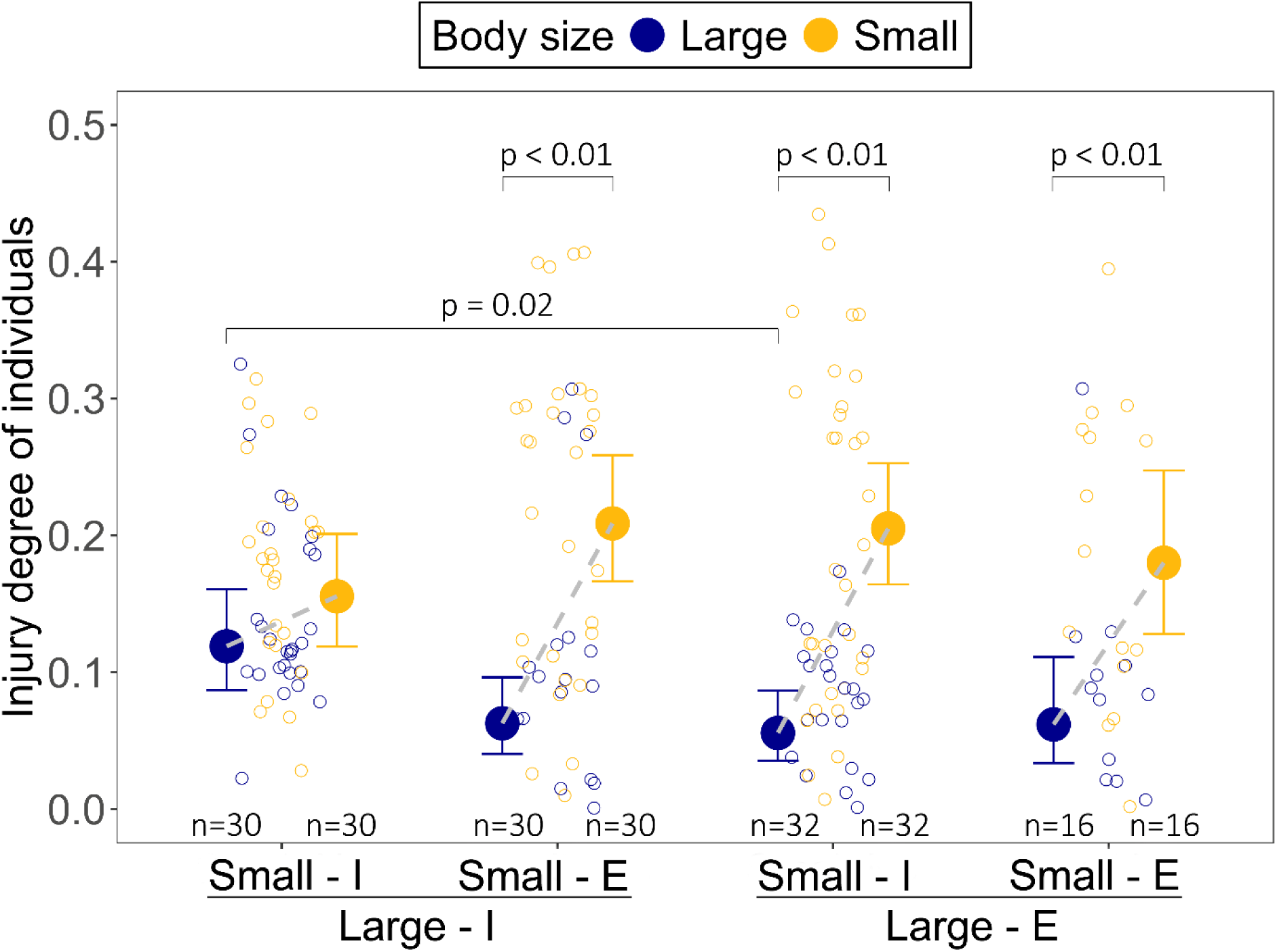
Effects of prior breeding experience and body size on individual injury degree during co-breeding. Raw data and associated mean ± SE values for injury degrees are shown for individuals from large- (purple closed circles) and small-pairs (yellow closed circles). X-axis labels indicate the level of breeding experience of individuals in large- or small-pairs: no breeding experience (inexperienced, I) and with breeding experience (experienced, E). Categories are labelled as Large-I / Large-E for large pairs and Small-I / Small-E for small pairs, respectively. Sample sizes (n) above X-axis indicate number of individuals. Significance values are shown above bar plot. N.S. indicates no significance (p > 0.05) (for statistics, see Table S1).

Survival rates were significantly higher in large individuals than in small ones (prob. ± SE: 0.90 ± 0.03 vs. 0.59 ± 0.05; odds.ratio = 6.44, 95%CI = 2.81 – 14.8; *χ^2^* = 26.85, *p* < 0.001; Table S1). However, contrary to our predictions, breeding experience did not significantly influence survival in either large or small individuals (Table S1).

### 3.2 Influence of breeding experience and body size on parental care behaviour and investment

Consistent with previous studies (Eggert & Müller, 1992; Komdeur et al., 2013), our results demonstrated the role of body size in determining parental care, as large pairs of individuals had greater access to the carcass compared to small pairs (Table S2). However, breeding experience influenced individual parental care differently in large and small individuals (Fig. 3; Table S2). As predicted, among large individuals, experienced and inexperienced individuals had similar rates of providing care; however, experienced individuals lost significantly more mass during breeding (Fig. 3A, B; Table S2). In contrast, experienced small individuals had a significantly lower rate providing care while also losing more mass than inexperienced small ones (Fig. 3A, B; Table S2). Parental care in large or small individuals was not directly influenced by the breeding experience of their co-breeders (Fig. 3A; Table S2). However, large individuals, regardless of their own experience, lost more mass when paired with experienced small individuals (Fig. 3B; Table S2), whereas this effect was not observed in small individuals (Fig. 3B; Table S2).

**Figure 3.**
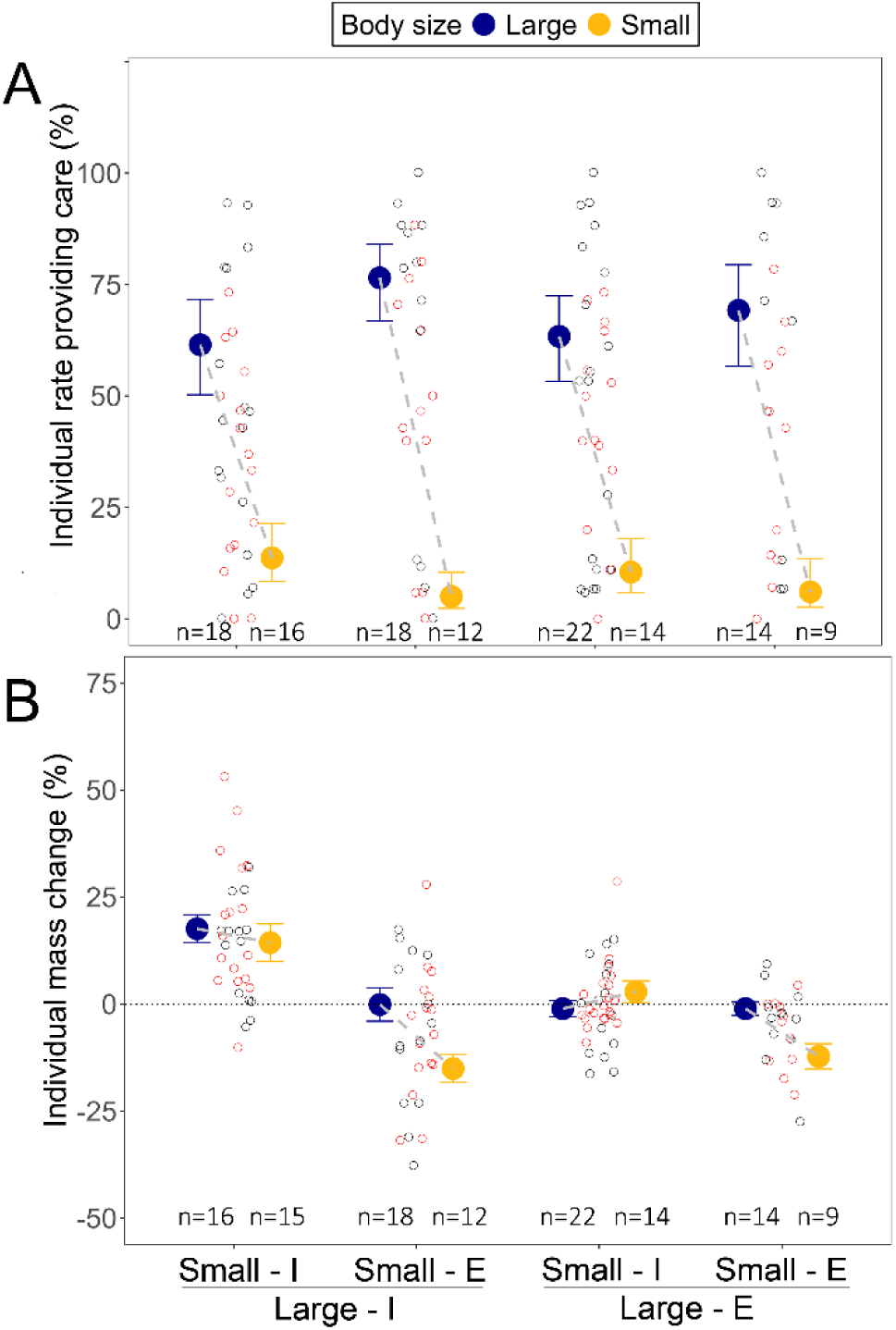
Effects of prior breeding experience and body size on individual rate providing care on the carcass (A) and mass change (B) during co-breeding. Mean ± SE values for percentage of rate providing care on the carcass and mass change are shown for individuals from large- (purple) and small-pairs (yellow). Raw data for percentage of rate providing care on the carcass and mass in female (red closed circles) and male (black closed circles) individuals are shown. X-axis indicates the level of breeding experience of individuals in large- or small-pairs: no breeding experience (inexperienced, I) and with breeding experience (experienced, E). Categories are labelled as Large-I / Large-E for large pairs and Small-I / Small-E for small pairs, respectively. Sample sizes (n) above X-axis labels indicate number of individuals. Significance values are shown above bar plot. N.S. indicates no significance (p > 0.05) (for statistics, see Table S2).

At the pair level, breeding experience had distinct effects on total parental care rate (Fig. 4; Table S2). Consistent with individual-level results, pairs of small individuals with breeding experience showed reduced total rates of parental care compared to inexperienced small pairs (prob. ± SE: 2.68 ± 1.12% vs. 7.33 ± 2.25%; odds.ratio = 0.35, 95%CI = 0.13 – 0.96; *χ^2^* = 4.35, *p* = 0.04; Fig. 4). In contrast, the total rate that large pairs spent on parental care was marginally affected by their breeding experience (prob. ± SE: 64.40 ± 3.74% vs. 67.50 ± 3.48%; *χ^2^* = 3.70, *p* = 0.054; Fig. 4; Table S2), but was not affected by the experience of small pairs (Fig. S2; Table S2). On average, the rate of inter-pair co-occurrence on the carcass was 8.0% (prob. ± SE: 0.08 ± 0.02; 95%IC: 0.05 – 0.13; N = 36). However, the rate was not significantly affected by the experience of large or small pairs (Fig. S2; Table S2).

**Figure 4.**
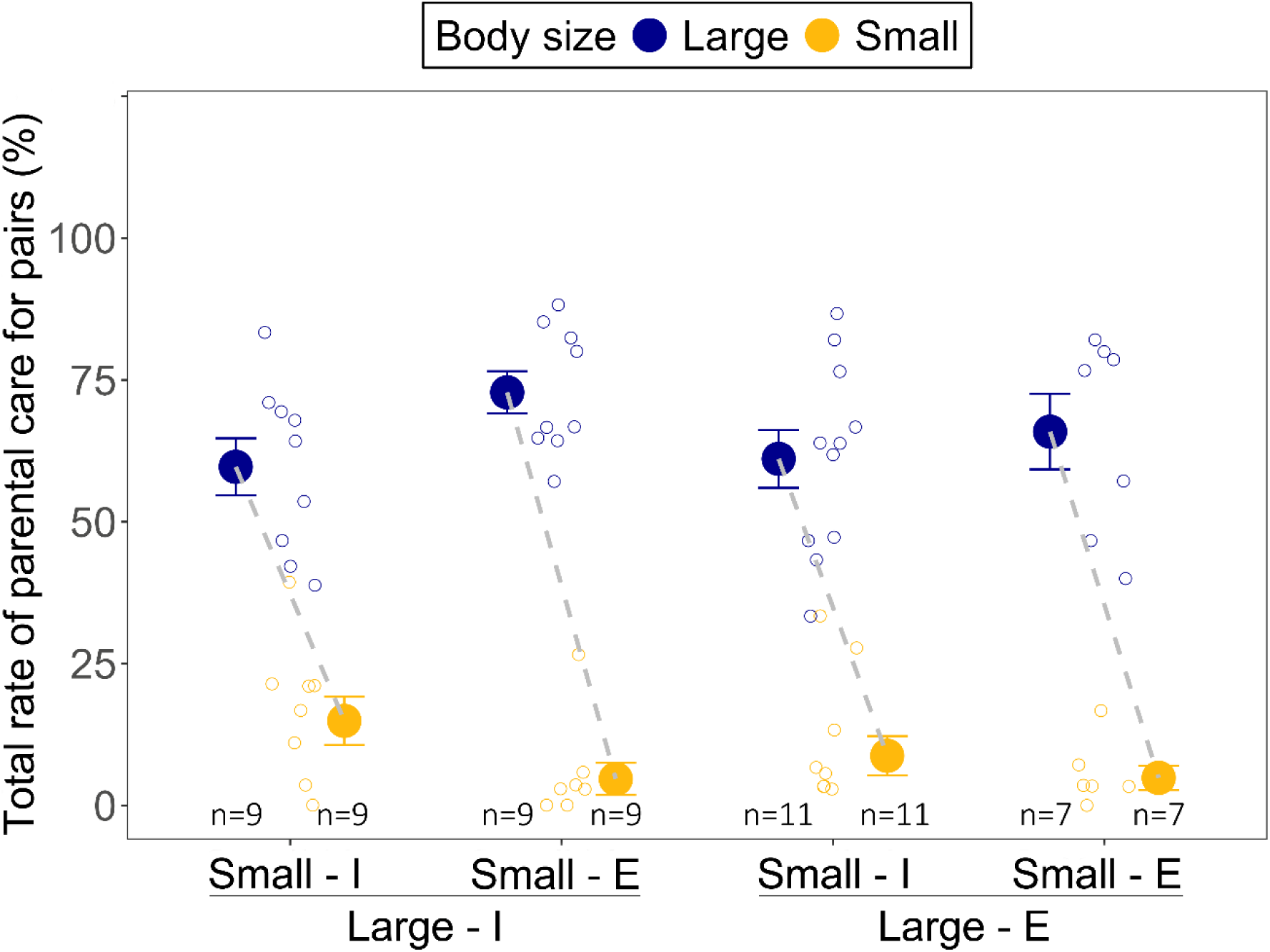
Effects of prior breeding experience and body size on the total rate of parental care for large and small pairs of individuals in co-breeding groups. Raw data and associated mean ± SE values for percentage of total rate providing care are shown for individuals from large- (purple closed circles) and small-pairs (yellow closed circles). X-axis labels indicate the level of breeding experience in large- or small-pairs: no breeding experience (inexperienced, I) and with breeding experience (experienced, E). Categories are labelled as Large-I / Large-E for large pairs and Small-I / Small-E for small pairs, respectively. Sample sizes (n) above X-axis indicate number of pairs. Significance values are shown above bar plot. N.S. indicates no significance (p > 0.05) (for statistics, see Table S2).

Our results also showed sex difference in parental care between large and small individuals. Large females had a higher rate in providing care than large males (prob. ± SE: 78.97 ± 2.92% vs. 54.49 ± 4.08%; odds.ratio = 3.14, 95%CI = 1.96 – 5.01; Table S2), whereas parental care rate was similar for small females and males (prob. ± SE: 8.09 ± 1.79% vs. 8.32 ± 2.03%; odds.ratio = 0.97, 95%CI = 0.49 – 1.93; Table S2). No sex differences in mass change were observed for large and small individuals (mean ± SE of females: 2.66 ± 1.99%, range: −31.83 – 53.09%; of males: 0.99 ± 1.96%, range: −37.73 – 31.99%; Table S2).

### 3.3 Influence of breeding experience and body size on carcass burial

As expected, our results showed that breeding experience negatively impacted group-level performance in carcass burial, but its effects differed between large and small individuals (Fig. 5; Table S4). Groups containing experienced small individuals exhibited lower degrees of carcass burial than groups with inexperienced small individuals at 38, 62, 86 and 110 h (Fig. 5; Table S4). However, this effect was not observed for large individuals (Fig. 5; Table S4). Furthermore, there was a significant interactive effect between the breeding experience of large and small individuals on carcass burial (Fig. 5; Table S4). In groups where the large individuals were inexperienced, the presence of experienced small individuals resulted in lower degrees of carcass burial (z = 2.47, *p* = 0.01; Fig. 5; Table S4). However, this negative effect was absent when the large individuals were experienced (z = 1.82, *p* = 0.07; Fig. 5; Table S4).

**Figure 5.**
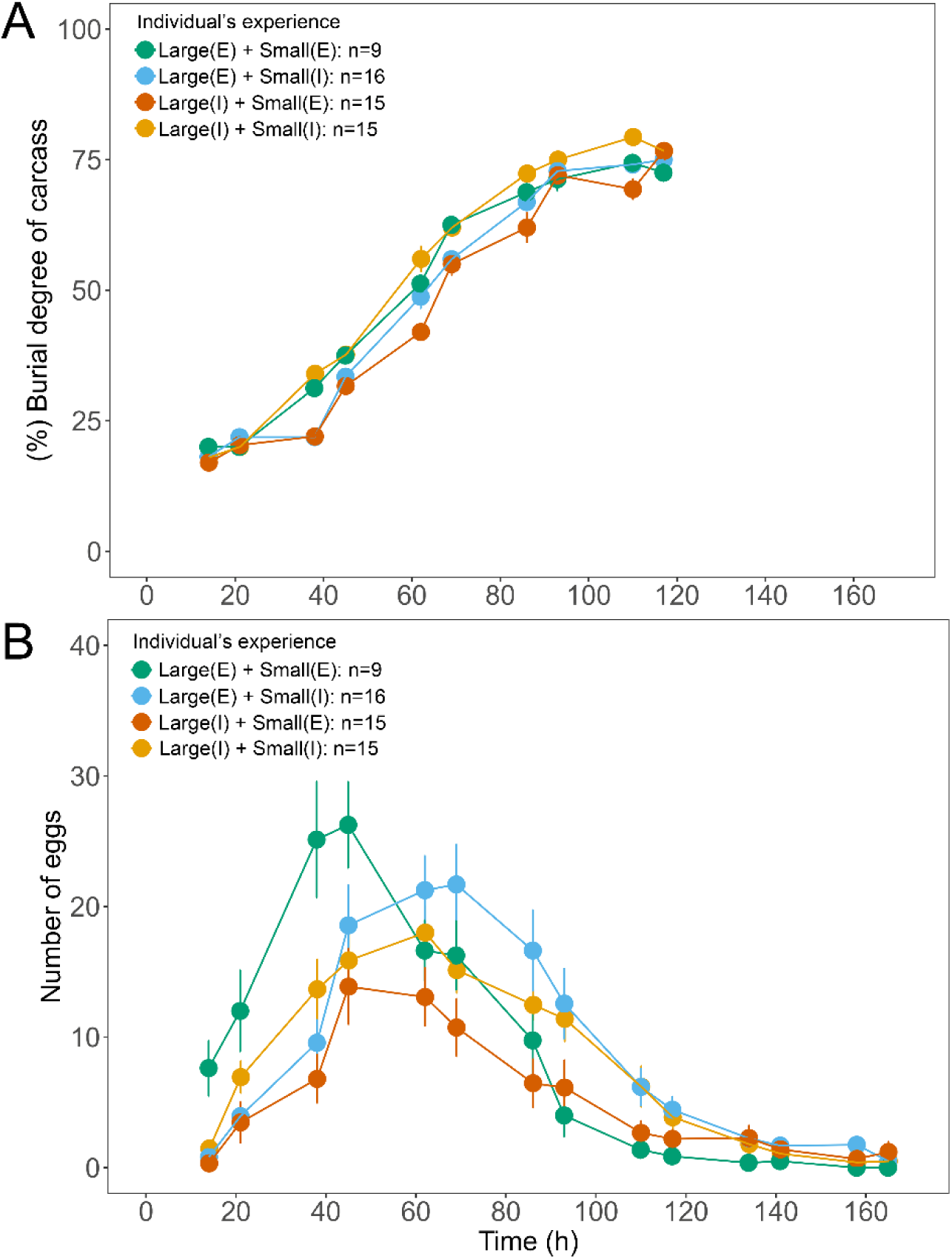
Effect of prior breeding experience and body size on the burial degree of carcass (A) and number of eggs (B) over observational time. Effects of breeding experience (experienced, E vs. inexperienced, I) of large and small pairs on burial degree of carcass: experience _(Large)_: χ^2^ = 10.71, p = 0.32; experience _(Small)_: χ^2^ = 7.30, p = 0.01; experience _(Large)_ × experience _(Small)_: χ^2^ = 22.80, p < 0.001. Mean ± SE values for burial degree of the carcass and number of eggs are shown (for statistics, see Table S4 and S5).

### 3.4 Influence of breeding experience and body size on egg laying

Across all groups, the average clutch size was 23.22 ± 1.43 eggs per group (i.e., relative clutch size per group). During the entire period of egg laying, number of eggs varied unimodally with the degree of carcass burial (*χ^2^* = 190.55, *p* < 0.001), peaking at intermediate burial levels (Fig. S4; Table S5). Consistent with our predictions, the breeding experience of large and small individuals jointly interacted to affect both the temporal dynamics and the number of eggs laid over time (Fig. 5; Fig. S3; Table S5). Notably, when both individuals were experienced, a higher number of eggs was laid during the initial observation interval compared to all other treatment groups, indicating a faster rate of egg production (Fig. 5B). In groups with inexperienced large individuals, the presence of experienced small individuals delayed the onset of egg laying compared to groups with inexperienced small individuals (mean ± SE: 36.00 ± 2.97 vs. 21.60 ± 2.97 h; z = −3.43, *p* = 0.001; Fig. 6A). However, no differences in larvae-hatching time were observed between these two treatment groups (Fig. 6B; Table S6). In contrast, when large individuals were experienced, this delayed onset of egg laying was not observed in the presence of experienced small individuals (mean ± SE: 20.00 ± 4.07 vs. 25.00 ± 2.88 h; z = 1.00, *p* = 0.32; Fig. 6A; Table S6). Instead, these groups exhibited earlier larval hatching times compared to those paired with inexperienced small individuals (Fig. 6B; Table S6).

**Figure 6.**
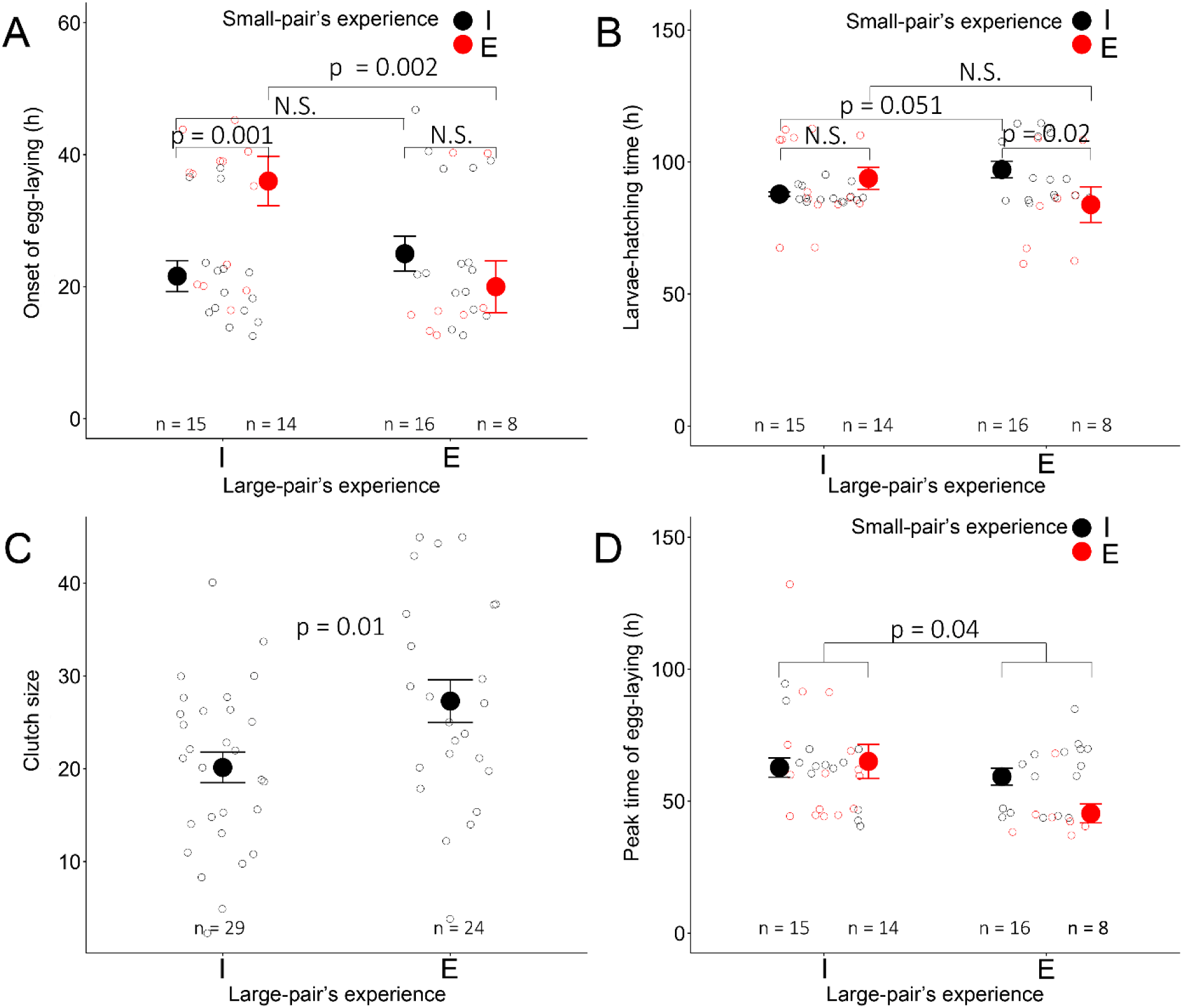
Effect of breeding experience of individuals in large and small pairs on (A) egg-laying time, (B) larvae-hatching time, (C) clutch size, and (D) peak time of egg-laying. X-axis labels indicate the level of breeding experience of individuals in large- or small pairs: no breeding experience (inexperienced, I) and with breeding experience (experienced, E). Raw data and associated means ± SE for small-pair individuals without (closed black circles) and with breeding experience (closed red circles) are shown. Number above X-axis indicates sample sizes. Significance p values are shown above bar plot. N.S. indicates no significance (p > 0.05) (for statistics, see Table S6).

Groups with experienced large individuals had larger clutch sizes compared to those with inexperienced large individuals (mean ± SE: 26.0 ± 2.54; 95%CI: = 21.4 – 31.4 vs. 18.4 ± 1.59; 95%CI: = 15.6 – 21.8), whereas small individuals’ experience had no effect on clutch size (mean ± SE: 22.2 ± 2.22; 95%CI: = 18.2 – 27.0 vs. 21.6 ± 1.80; 95%CI: = 18.3 – 25.4; Fig. 6C; Table S6). Breeding experience had a significant effect on peak egg-laying time (F = 4.37, *p* = 0.04 and F = 0.89, *p* = 0.36; Fig. 6D), but not on its duration time (F = 0.66, *p* = 0.42 and F = 2.11, *p* = 0.52; Table S6).

### 3.5 Influence of breeding experience and body size on reproductive success of co-breeding groups

Reproductive success was significantly influenced by the breeding experience of both large and small individuals, as well as their interaction (Table S7). Groups with experienced small individuals produced significantly more offspring than those with inexperienced small individuals (mean ± SE: 30.70 ± 2.37 vs. 24.20 ± 1.80; *χ^2^* = 5.31, *p* = 0.02; Table S7). In contrast, the breeding experience of large individuals did not have a significant effect on brood size (*χ^2^* = 0.26, *p* = 0.61; Table S7). When examining interaction effects, in groups with inexperienced large individuals, brood size was similar regardless of the small individuals’ experience (mean ± SE: 26.10 ± 2.75 vs. 26.60 ± 2.97; z = −0.12, *p* = 0.91; Table S7). However, in groups with experienced large individuals, those with experienced small individuals produced significantly more offspring than those with inexperienced small individuals (mean ± SE: 36.10 ± 4.06 vs. 21.90 ± 2.16; z = 3.34, *p* < 0.001; Fig. 7A; Table S7). Breeding experience did not significantly affect brood mass, mean larval mass at dispersal, or offspring survival to adulthood (Fig. 7B; Table S7).

**Figure 7.**
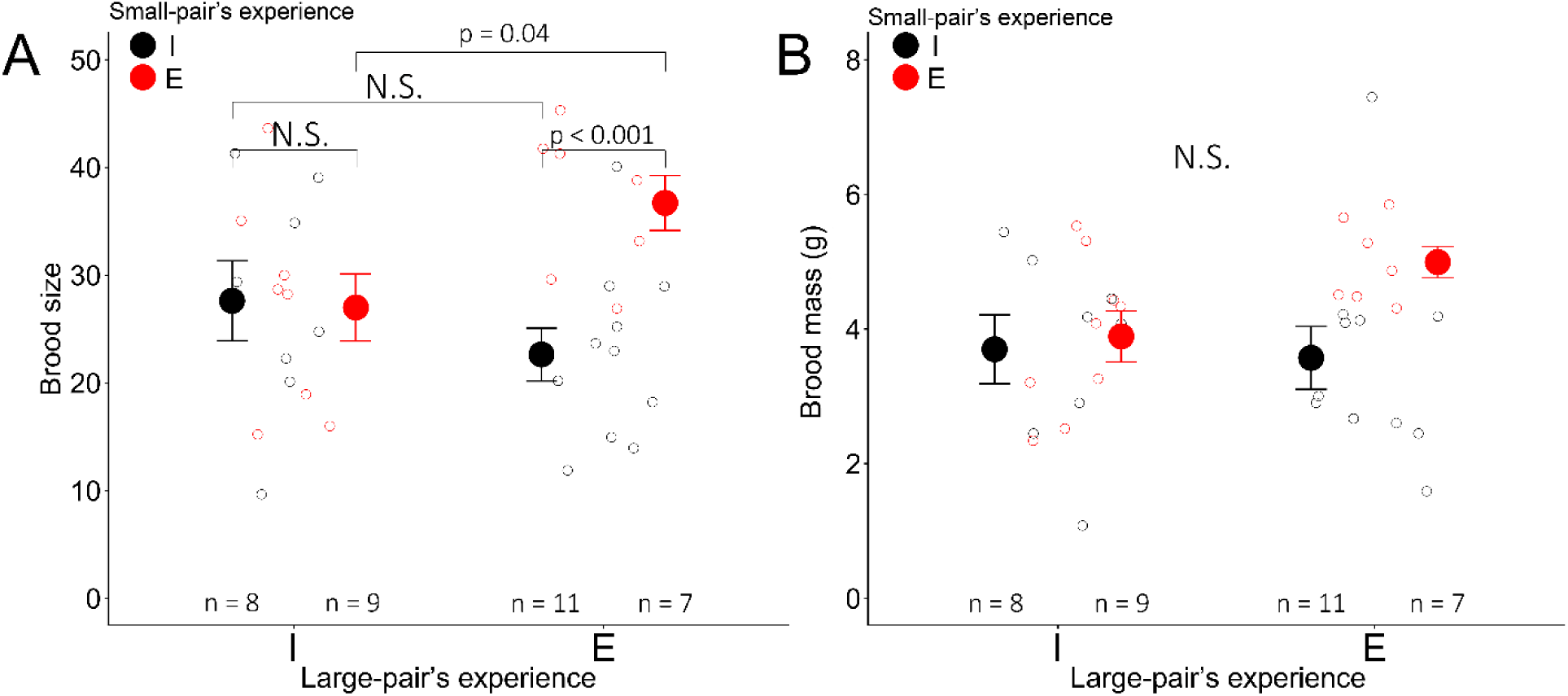
Effect of breeding experience of individuals in large and small pairs on (A) brood size and (B) brood mass of groups in co-breeding of burying beetles. X-axis labels indicate the level of breeding experience of large pairs: no breeding experience (inexperienced, I) and with breeding experience (experienced, E). Raw data and associated means ± SE for small-pair individuals without (closed black circles) and with breeding experience (closed red circles) are shown. Significance p values are shown above bar plot. N.S. indicates no significance (p > 0.05) (for statistics, see Table S7).

### 3.6 Is the impact of breeding experience on individual behaviour and fitness manifested through the direct consequence of prior breeding?

Contrary to our predictions, our results showed that an individual’s mass change and reproductive success in prior breeding events did not affect its injury degree and survival in co-breeding groups (Table S9). During prior breeding, individuals that invested more time in parental care gained more or lost less mass (F_1,66_ = 11.01, *p* = 0.001; Fig. S5; Table S10). However, prior mass changes had a significant negative effect on parental care time in subsequent co-breeding events, but did not affect mass change in those events (Table S11). In contrast, prior parental care time did not predict either parental care or mass change in later co-breeding events (Table S11). Similarly, prior reproductive success negatively influenced parental care time in subsequent co-breeding events, but had no effect on mass change (Table S11).

## 4 DISCUSSION

Here, we investigated the effects of prior breeding experience and body size of burying beetle pairs on subsequent social interactions, individual parental care, and group-level reproductive success in co-breeding events. Overall, our findings suggest that co-breeding groups may benefit from experienced members through reduced aggression and improved reproductive coordination (Billman et al., 2014; Ward et al., 2009). Our results also tentatively suggest that accumulated reproductive effort seems not to be costly to an individual’s future competitive ability in the context of co-breeding. However, this interpretation requires careful consideration of methodological distinctions from prior work on reproductive costs. First, our measure of reproductive effort reflected natural variation in reproductive history rather than a controlled manipulation such as standard brood size (though additional analyses including prior brood size as a variable did not change our conclusions; Table S9 and S10). Second, comparisons between breeders and non-breeders encompass a suite of physiological and behavioural differences beyond mass change (Steiger et al., 2011; Boncoraglio & Kilner, 2012). Third, unlike studies using size-matched individuals to isolate competitive ability (e.g., Richardson et al., 2020), our injury and survival measures reflect outcomes of within-group social interactions.

### 4.1 Effect of breeding experience on injury and survival in co-breeding groups

Our results demonstrate that both breeding experience and body size influence aggressive interactions in co-breeding groups. As predicted, prior breeding experience reduced injury rates in large (typically dominant) but not in small (typically subordinate) individuals (Fig. 2), suggesting that experience may allow dominants to better deal with aggression without offsetting the competitive disadvantages of smaller body size (Palmer et al., 2023). Notably, experienced large individuals sustained fewer injuries when co-breeding with inexperienced individuals, likely due to improved fighting skills and strategies. In contrast, small individuals gained no such benefit from breeding experience, indicating that subordination constrains an individual’s ability to mitigate aggression, and that injuries may result largely from direct aggression rather than behavioural modulation based on the experience of others (Young et al., 2006).

Our findings highlight the critical role of body size in establishing dominance, which in turn influences aggression outcomes (Huntingford et al., 1990; Mulrey et al., 2015). Larger individuals suffered fewer injuries and exhibited higher survival, consistent with body size conferring a competitive advantage (Matthews & Wong, 2015; Taborsky et al., 2012). For example, in the American redstart *Setophaga ruticilla*, larger males and females prevail in territorial disputes (Marra, 2000), while larger male African lions (*Panthera leo*) often secure resources and modulate aggression through displays of dominance rather than physical confrontation (Palmer et al., 2023). Interestingly, in this species, breeding experience was not associated with survival in either large or small individuals, suggesting that reproductive costs do not scale up to immediate survival risks, and that survival is primarily dictated by size-related dominance. One explanation is that prior breeding experience modifies an individual’s competitive strategy. Although prior reproduction can alter competitive ability and fitness, such as, declined body condition and reduced motivation to engage in tense conflicts (Harrison et al., 2011), we found no correlation between injuries or survival of individuals and prior weight change or parental effort (Table S9). We therefore suggest that prior breeding experience may reduce aggression between individuals (Richardson et al., 2020), but its effects are more pronounced in dominants than in subordinates. A comparable example is observed in the banded mongooses *Mungos mungo*, where older, more experienced individuals exhibit reduced aggression through grooming, enhancing group cohesion (Preston et al., 2021).

### 4.2 Effect of breeding experience on parental behaviour and performance in co-breeding groups

Our results show that prior breeding experience may influence parental care behaviour and investment, and that these effects depend on an individual’s size-related dominance status. Among large (dominant) individuals, experienced beetles provided care comparable to inexperienced ones but suffered greater mass loss, consistent with greater investment in current reproduction despite accumulated cost from prior breeding (Keppner et al., 2020; Trumbo & Xhihani, 2015). One explanation is provided by the terminal investment hypothesis (Nephew et al., 2009; Velando et al., 2006), which posits increased investment in current reproduction as residual reproductive value declines, such as worsening body condition and declined lifespan (Jasienska, 2020; Podmokła et al., 2014). While we did not detect reduced survival in experienced individuals, their diminished body condition may still trigger this strategic shift. Dominant status likely ensures large individuals priority access towards resources, allowing them to offset these costs and allocate more resources to offspring. Experienced small (subordinate) individuals, in contrast, tended to spend less time in parental care and lost more mass than inexperienced small individuals, suggesting that prior breeding imposes energetic constraints on subsequent reproductive investment, leading subordinates to prioritize self-maintenance over parental care (Dietemann et al., 2008; Lee et al., 2014). Reduced care by subordinates may also reflect limited future benefits or restricted resource access, particularly when dominants monopolize the resources (Chemnitz et al., 2017; Hodge et al., 2011; Keppner et al., 2020). Similar results are found in cooperatively breeding birds, where subordinates provide less help in current reproduction due to high costs of resource acquisition and small prospects of territory inheritance (Kingma, 2017). Alternatively, lower competitive ability in experienced small individuals may reduce their access to carcass, and which further leads to consuming less of the resources (Boncoraglio & Kilner, 2012; Trumbo & Xhihani, 2015). Interpreting this investment also requires considering beetle age. At approximately 52 days post-eclosion, residual reproductive value is universally low, so both experienced and inexperienced individuals should be driven toward terminal investment. Our results suggest, however, that condition-dependent differences in terminal investment might be particularly pronounced in this later-life context (Creighton et al., 2009). Prior breeding experience likely intensifies this response beyond what age alone produces, while body size determines whether an individual has the resources to buffer the resulting costs. Future studies comparing younger and older same-sized individuals would help test how age shapes the expression of these evolved trade-offs in reproduction.

Our results also indicate that individual parental behaviour depends on the breeding experience of group members. The presence of experienced small individuals did not affect the parental care time of large individuals, but significantly increased their mass loss compared to co-breeding with inexperienced small individuals. This suggests that dominants may compensate for reduced care efforts by their co-breeders (Savage et al., 2013; van Boheemen et al., 2019). These effects of breeding experience are not fully explained by prior reproductive investment (Harrison et al., 2011; Pilakouta et al., 2016). Although prior mass change negatively influenced parental care time in subsequent co-breeding, prior parental care time had no such effect (Table S11). This dissociation indicates that the influence of breeding experience on later behaviour is not simply through accumulated energetic costs from previous reproduction. Instead, breeding experience may shape subsequent behaviour through the acquisition of reproductive skills, behavioural competence, or improved investment strategies, which make experienced individuals more efficient at allocating resources, caring for offspring, or interacting with partners (Clutton-Brock, 1991; Gross & Sargent, 1985). Mass change may also be a limited proxy for reproductive effort, as changes in body mass or parental care time do not fully capture the physiological, nutritional, or microbial benefits gained during reproduction. Benefits gained from prior carcass access, such as macronutrients or beneficial microbiota involved in carcass preservation and defense, could influence future conditions and behaviour without necessarily producing detectable net mass gain (Shuka et al., 2018; Duarte et al., 2018). Beyond their own state (Benowitz et al., 2013; Billman et al., 2014), focal individuals also appear to adjust their behaviour in response to the presence and states of others (Dantzer et al., 2017; Pilakouta et al., 2015). Similar patterns are observed in other species, such as dominant meerkats (*Suricata suricatta*) adjusting aggression to subordinates’ age and reproductive status (Macleod et al., 2015; Young et al., 2006), and more broadly across taxa where individuals modulate investment according to other group members’ contributions (Savage et al., 2013; Van de Loock et al., 2023). This demonstrates that responses to other group members’ states are independent of the effects of group members’ behaviour. We acknowledge that our limited sample sizes may affect the strength and reliability of some results, and these should be interpreted with appropriate caution. Future theoretical and empirical research with larger sample sizes is encouraged to examine how focal individuals respond to the presence and behaviour of their group members through the effect of their states.

### 4.3 Effects of breeding experience on group-level performance in carcass burial and egg laying

Our results show that breeding experience may influence group-level performance in carcass burial, with effects varying by size-related dominance status. Groups containing experienced small individuals performed worse in carcass burial than those with inexperienced small individuals, suggesting reduced collective effort from experienced subordinates. However, this decline was partially offset when large individuals were also experienced, as groups with both experienced small and large individuals outperformed groups with only experienced small individuals. This suggests that large individuals adjust their own contribution according to both their experience and their co-breeder’s effort, and that individual contributions to collective tasks depend jointly on experience and size-related dominance status, although collective efforts in carcass burial can reduce individual workload (Liu, Chan, et al., 2020; Sun et al., 2014).

Breeding experience was also associated with egg-laying timing, which covaried with burial performance. Groups with experienced large individuals showed better carcass burial performance and initiated egg laying earlier than groups with inexperienced large individuals (Table S4 and S5), suggesting that egg-laying is adjusted to better track burial progress (Safryn & Scott, 2000; Trumbo & Wilson, 1993). Such coordination is critical for larval fitness, since offspring hatching too early on an unburied carcass or too late on a depleted one may suffer from nutritional deficiencies (Rozen et al., 2008).

Our results show that groups with experienced large individuals laid larger clutches, likely due to large, dominant individuals investing more heavily in egg production. This aligns with dominant individuals investing more in egg production based on their residual reproductive value and parentage uncertainty (Nephew et al., 2009; Richardson et al., 2020). The observed larger clutches may indicate greater egg-laying synchrony among co-breeders, which can reduce reproductive skew, larval cannibalism, and brood parasitism by subordinates (Hodge et al., 2011; Müller & Eggert, 1990; Quinn et al., 2012). The reproductive synchronization is also found in other social species (King & Cowlishaw, 2009; Riehl, 2021), such as the communal-breeding banded mongoose (*Mungos mungo*), where synchronized births reduce competition costs and maximize survival of pups (Hodge et al., 2011). Compared to studies using shallower peat layers (∼ 1cm) (e.g., Richardson & Smiseth, 2020), we note that the clutch-size estimates of this study may underestimate absolute egg numbers as eggs visible in the deeper substrate (∼ 3cm layer of peat) may have been missed. However, because this potential bias likely occurs across treatments, this may not invalidate our comparative conclusions. Interestingly, we also found an interaction between experience and body size in shaping egg-laying dynamics. When large individuals were inexperienced, the presence of experienced small individuals delayed egg-laying onset, suggesting dominants may strategically adjust egg-laying timing in response to a perceived threat from experienced subordinates. In contrast, this delay disappeared when the large individuals were experienced, and pairs of experienced co-breeders instead showed an accelerated initial rate of egg production (without a shift in peak timing), indicating that when both co-breeders are experienced, enhanced reproductive synchronization may effectively mitigate social conflicts over reproduction. Comparable patterns are observed in zebra finches (*Taeniopygia guttata*), where experienced females initiate clutches earlier with new partners, with enhanced success in chick rearing (Baran & Adkins-Regan, 2014), and in chacma baboons (*Papio ursinus*), group synchronization correlates with reproductive status of group members, such as females’ pregnancy (King & Cowlishaw, 2009). While dominants cannot completely suppress subordinate reproduction, restricting access to resources or mates can reduce subordinate fecundity and alter their behaviour (Clutton-Brock, 2009; Eggert et al., 2008).

However, breeding experience may buffer this constraint because experienced individuals may have greater energetic reserves, allowing them to reproduce less dependent on resource access (Eggert & Müller, 2000; Trumbo et al., 1995) and to shift investment toward their own reproduction rather than collective tasks such as carcass burial and cooperative care (Eggert et al., 2008; Liu, Chan, et al., 2020). This is also seen across taxa, for example, an important role of breeding experience in shaping flexible reproductive strategies in zebra finches (Baran &

Adkins-Regan, 2014). Because we could not assign reproduction to individuals within a group, it remains unclear whether increased clutch size reflects greater egg production by dominants, subordinates, or both. On similarly sized carcasses (∼25g), dominants typically produce the vast majority (∼86%) of the offspring in co-breeding groups (Ma et al., 2025), suggesting that changes in group clutch size likely reflect adjustments in dominant investment. However, we acknowledge that the boundary between co-breeding and brood parasitism (or satellite behaviour) remains inherently blurred in this system. Co-breeding typically involves shared parental care and joint breeding effort (Cant, 2000; Eggert & Müller, 2000; Riehl, 2021), whereas subordinates may instead sneak a small share of reproduction while contributing little to carcass preparation and offspring provisioning. This variance in reproductive skew likely shapes the behavioural dynamics and parental investment. While our experimental design successfully generated co-breeding events, the observed variation in cooperative investment underscores the complexity of these interactions. Determining how breeding experience influences within-group oviposition, and how resulting shifts in investment translate into group- and individual-level reproductive benefits, will require combining behavioural observation with molecular parentage data.

### 4.4 Co-breeding groups benefit from having experienced individuals

Our results show the positive effect of breeding experience on group reproduction. Groups with experienced large individuals laid larger clutches, though brood size remained similar to those of groups with inexperienced large individuals, suggesting that experienced dominants increase reproductive investment, possibly to compensate for fitness costs from prior breeding (Creighton et al., 2009; Ward et al., 2009). When large individuals were experienced, the presence of experienced small individuals was associated with higher reproductive success and lower costs of co-breeding, reflecting reduced reproductive competition (Cant, 2011; Richardson et al., 2020; Riehl & Strong, 2019). Among co-breeders, a mutual tolerance may emerge as a ‘best-of-a-bad-job’ strategy, adopted when the costs of evicting a competitor outweigh the costs of sharing resources (Liu, Chen, et al., 2020; Riehl, 2021; Riehl & Strong, 2019). Such tolerance is also influenced by indirect costs, for example, in the joint-laying pukeko (*Porphyrio porphyrio melanotus*), the risk of brood desertion forces females to tolerate eggs laid by others (Quinn et al., 2012). Because the decision to cooperate or defect depends jointly on an individual’s residual reproductive potential and competitive ability (Lee et al., 2014; Robertson et al., 1998), our findings suggest that prior breeding experience is a key factor shaping this decision. Experienced co-breeders appeared to adopt a more cohesive strategy, reducing overt competition, adjusting parental care and reproductive strategies (particularly in egg-laying timing and synchronization), and negotiating contributions to collective investment. Such tolerance may be more prevalent among experienced co-breeders because they are less capable of monopolizing resources or excluding others completely (Pitera et al., 2021; Richardson et al., 2020; Richardson & Smiseth, 2020; Riehl, 2021). Although breeding imposes reproductive costs (Ward et al., 2009), these can be offset by the benefits of having helpers, such as shared offspring care or defense. While we did not observe such benefits empirically, such group benefits from joint defense are documented in other burying beetles and taxa (Eggert & Müller, 1992; Sun et al., 2014; Riehl & Strong, 2019), highlighting how tolerance can evolve as a strategic response to shared reproduction.

Together, these findings show that prior breeding experience reduced aggression and altered parental care investment, advancing our understanding of how experience and competitive ability jointly shape cooperation and conflict in facultative social breeders. Future work that experimentally manipulates reproductive effort, tracks individual reproductive contributions directly, and tests these dynamics across ecological contexts would help clarify how experience and reproductive costs interact to influence competitive ability and the outcomes of social interactions, and how general these patterns are across social systems. More broadly, individuals in social systems can use cues about the presence and state of others, during and after breeding, to guide their behaviour (Cant, 2011; Clutton-Brock, 2009; Quinn et al., 2012). Although our power analyses via computer simulations have limitations, they confirmed that our sample sizes were sufficient to reliably detect the effect sizes observed. We nonetheless encourage future work with larger sample sizes to build on these findings, examining how individuals integrate social cues to modulate behaviour and optimize reproductive strategies, and how breeding experience shapes the allocation of resources and reproduction within groups.

## Acknowledgement

We thank Daniel Rozen of Leiden University for supporting laboratory beetles and frozen mice for our experiment. We also thank Allison Muller, Maaike A. Versteegh and Martijn Egas for their comments on the manuscript, and Martijn Salamons for organizing housing for our beetles. This work was funded by a grant of The Netherlands Organization for Scientific Research (NWO-TOP-854.11.003) to J.K., and by KNAW Fonds Ecologie (KNAWWF/807/19021) and a PhD scholarship from China Scholarship Council (CSC-201506230168) to L.M.

## Author Contributions

LM and JK conceived the ideas and designed methodology; LM collected the data; LM, KJB, and MH analysed the data; LM led the writing of the manuscript. All authors contributed critically to the drafts and gave final approval for publication.

